# Temperature Shapes a Dominant Coral-Algal Symbiosis across the Eastern Tropical Pacific

**DOI:** 10.64898/2026.12.15.773518

**Authors:** Lisa A. Zimmermann, Sonia Bejarano, Michael T. Connelly, Sean Connolly, Laura F.B. Marangoni, Inti Keith, Juan José Alvarado, Cindy Fernández García, Nicolas N. Duprey, Alan D. Foreman, Ana M. Millán-Marquéz, Dana A. Velasco-Montoya, Fernando A. Zapata, Matthieu Leray

## Abstract

**Aim:** Assess how temperature and turbidity structure *Pocillopora*-Symbiodiniaceae associations and coral-symbiont functioning across the Eastern Tropical Pacific (ETP).

**Location:** Panama (Las Perlas, Coiba), Colombia (Malpelo, Utría, Gorgona, Cupica), Ecuador (Galápagos), Costa Rica (Cocos), France (Clipperton).

**Taxon:** Cauliflower coral (*Pocillopora*), dinoflagellates (Symbiodiniaceae).

**Methods:** We identified coral lineages using the mitochondrial open reading frame (mtORF) and characterised symbiont communities using high-throughput internal transcribed spacer 2 (ITS2) across ten ETP localities. Protein biomass, tissue chlorophyll-a concentration and symbiont cell density were measured as proxies for coral-symbiont functioning. Influence of sea surface temperature (SST) and turbidity proxies [chlorophyll-a and coloured dissolved organic matter (CDOM)] on symbiont community structure and coral physiology was tested using distance-based redundancy analyses and linear mixed-effects models, respectively.

**Results:** Three *Pocillopora* mtORF haplotypes were found: 1 (n = 282), 3a (n = 84), and 3b (n = 5), grouped as Types 1 and 3. Type 1 was widespread across the ETP; Type 3 occurred mainly at continental localities. *Durusdinium glynnii* generally dominated corals on warmer continental reefs, while *Cladocopium latusorum* (in Type 1) and *C. pacificum* (in Type 3) dominated corals on oceanic reefs. SST significantly shaped symbiont structure in Type 1, whereas CDOM did not. In Type 3 corals, no environmental variables showed significant effect on symbiont community structure. Protein, chlorophyll-a and symbiont density declined at warmer localities in both types, with steeper declines in Type 3. CDOM showed no detectable effect on symbiont structure or physiology, potentially reflecting variability not captured by monthly means.

**Main conclusions:** Temperature is an important driver of *Pocillopora*-Symbiodiniaceae symbioses across the ETP, with coral lineage-specific responses. Stronger temperature-linked physiological responses in Type 3 and lower diversity of algal symbiont ITS2 type profiles suggest greater symbiont specialization and narrower environmental range. These lineage-specific sensitivities to temperature may help predict *Pocillopora* resilience under climate change.

## Introduction

The ability of organisms to adapt and acclimatize to environmental variations underpins their survival and evolutionary success. In many systems, symbiotic interactions - defined here as interactions between two or more organisms in which at least one partner benefits - can shape the range of environments organisms can occupy and the resources they can exploit (Wilkins et al., 2019). The obligate association of corals with photosynthetic dinoflagellates (family Symbiodiniaceae) is a classic example of the role of symbiosis in shaping ecological niches. Referred to as algal symbionts throughout, these dinoflagellates allow corals to thrive in nutrient-poor tropical oceans while also influencing the range of environmental conditions they can occupy (Muscatine & Hand, 1958). Corals can host multiple symbiont lineages simultaneously within a single colony, forming mixed symbiont communities that can shift in dominance in response to factors such as temperature, light availability and nutrients (A. C. Baker, 2003; A. C. Baker et al., 2004; Cunning & Baker, 2020; Stat & Gates, 2011). For example, algal symbiont community structure and density can vary in response to turbidity mediating the contribution of photosynthesis to the coral’s energy budget (Anthony & Fabricius, 2000; Fabricius, 2005). In addition, algal symbiont cells can adjust physiologically to environmental conditions (e.g., adjust photosynthetic performance) albeit within a limited tolerance range. For example, prolonged exposure to elevated temperatures reduces photosynthetic efficiency by damaging photosystems within the symbionts (Jones et al., 1998; Rädecker et al., 2021; Rowan et al., 1997; Warner et al., 1999). This flexibility may expand the range of environmental conditions under which corals can persist. Despite this extensive body of work on the influence of environmental conditions on coral symbioses, much of it is based on short-term experiments or surveys of a few sites. How coral-symbiont associations and functioning vary across broad environmental gradients and whether these patterns differ among closely related coral species, remain poorly resolved at biogeographic scales. Understanding how different coral-algae symbioses cope with a wide range of environmental conditions is key to predicting their responses to climate change.

The Eastern Tropical Pacific is an ideal biogeographic region to test how environmental conditions shape coral symbioses (Leray et al., 2021). Coral reefs and coral communities across this region, which are dominated by a few species of branching (genus *Pocillopora*) and massive corals (genera *Porites* and *Pavona*), experience strong environmental gradients driven by upwelling, seasonal climate variability, the influence of major oceanographic currents and interannual climate variability associated with the El Niño-Southern Oscillation (ENSO) (Foreman et al., 2024). These gradients provide a natural laboratory for examining how environmental conditions shape coral-algal symbioses across large spatial scales. The conditions range from thermally fluctuating, turbid, and nutrient-rich to generally cooler, clearer, and more nutrient-poor areas (Fiedler & Lavín, 2017; Smith et al., 2017). Among these environmental gradients, temperature is likely to be particularly important because it directly affects the physiology of both corals and their algal symbionts and is a major driver of coral bleaching and mortality worldwide (González-Rivero et al., 2026).

Within the ETP, species limits within the genus *Pocillopora*, which is dominant on many reefs and coral communities across the region (P. W. Glynn, 2017), are now well characterised. Because highly plastic and often convergent colony morphologies and skeletal characters in *Pocillopora* species are poor indicators of species identity (Oury et al., 2023; Pinzón & LaJeunesse, 2011), molecular methods have become central for identifying lineages. The mitochondrial open reading frame (mtORF), a variable region of the *Pocillopora* mitochondrial genome has been used for distinguishing lineages in the ETP (Pinzón & LaJeunesse, 2011; Gélin et al., 2017; Flot et al., 2008), and only recently have genomic studies started integrating mtORF haplotypes with nuclear markers and biogeographic information to clarify their correspondence to classic species names (Connelly et al., 2026; Oury et al., 2023). These genomic analyses show that mtORF Type 1a (ORF27) and the closely related Types 3 (ORF46 and ORF47) are the two dominant *Pocillopora* lineages in the region (Connelly et al., 2026). Under the revised taxonomy, mtORF Type 1a corresponds to *P. capitata* and *P. meandrina*, while Type 3a corresponds to *P. lacera* (Connelly et al., 2026). Additionally, these coral lineages have well-characterised associations. *Cladocopium latusorum* occurs frequently in association with *Pocillopora* mtORF Type 1, *Cladocopium pacificum* in association with mtORF Type 3, and *Durusdinium glynnii* in association with both *Pocillopora* mtORF types (A. C. Baker et al., 2004; Cunning & Baker, 2020; Millán-Márquez et al., 2024; Stat & Gates, 2011). In the Colombian Pacific, *Cladocopium* lineages were found to be dominant in symbiont communities at the cooler and less turbid oceanic localities (Malpelo and Gorgona), whereas *D. glynnii* was more common at thermally variable and turbid continental localities (Cupica and Utría) (Millán-Márquez et al., 2024), suggesting that environmental context shapes symbiont associations. Whether these patterns extend across the broader ETP remains unknown. While previous work in the ETP has demonstrated *Pocillopora* lineage distributions, symbiont associations and environmental responses, our study evaluates these together regionally.

In this study we built on these foundations to ask how *Pocillopora*-Symbiodiniaceae symbioses are influenced by sea surface temperature (SST) and turbidity (surface chlorophyll-a, and CDOM) across the ETP region. More specifically, we asked two central questions: (1) How do environmental conditions influence *Pocillopora*-Symbiodiniaceae associations? (2) How do environmental conditions influence physiological indicators of coral-symbiont functioning? We expected corals from warmer and more turbid environments to host *Durusdinium*-dominated symbiont communities, while those from cooler and clearer reefs were expected to host *Cladocopium*-dominated ones (Hoadley et al., 2019; Millán-Márquez et al., 2024; Palacio-Castro et al., 2023). We expected warmer environments to be associated with reduced chlorophyll-a concentrations, lower symbiont densities and potentially reduced tissue biomass (Anthony & Fabricius, 2000; Fabricius, 2005; Jones et al., 1998; Rädecker et al., 2021; Warner et al., 1999).

## Materials and Methods

### Study region and sampling

We collected ∼5 cm fragments of *Pocillopora* at 14 reef sites across five ETP localities (Las Perlas, Coiba Island, Clipperton Island, Galápagos North and Galápagos South) between 2020 and 2023 (**Fig. 1**). Our combined molecular dataset included 163 colonies from these five localities, supplemented with data from 185 additional colonies from four Colombian Pacific localities (Millán-Márquez et al., 2024) and 36 additional colonies from a recent *Pocillopora* species-delimitation study for Cocos Island localities (Connelly et al., 2026)0/0/0000 0:00:00 AM. In this study, “localities” refer to broader geographic areas (gulfs, islands or archipelagos), while “sites” refer to individual reefs within each locality. One fragment was used for *Pocillopora* lineage molecular identification and for Symbiodiniaceae community profiling and, where available, the second fragment from the same colony was used for physiological analyses (127 colonies across 14 sites in five localities: Las Perlas, Coiba, Galápagos North and South, Clipperton). Samples were collected outside major seasonal upwelling periods to minimize short-term environmental variations that could obscure broader biogeographic patterns (Castrillón-Cifuentes et al., 2023; Cunning & Baker, 2020; Rädecker et al., 2021). At Clipperton Island, sampling in 2023 coincided with an anomalously shallow thermocline-associated cold-water bleaching event below 25m (Foreman et al., 2024) and corals sampled at 12m were not visibly affected. This short-term variability at depth is not represented in the long-term satellite-derived SST used in our analyses. Samples for molecular profiling of Symbiodiniaceae communities were preserved in DNA/RNA shield (Zymo) and stored at −20°C on site and later stored in −80°C. Samples used for physiological analyses were frozen in liquid nitrogen on site and later stored in −80°C. Collected depths ranged from 1.5-18m (mean = 6.75 ± 4.40m). To complement our dataset, we downloaded publicly available Symbiodiniaceae community profiling data from the Symportal (Hume et al., 2019) for the 185 colonies collected from four Colombian Pacific localities (Cupica, Utría, Gorgona, Malpelo) (Millán-Márquez et al., 2024). mtORF sequences for these corals were provided by the corresponding author. For consistency with our study, which included samples from a single year per locality, we used the most recent year from each Colombian Pacific locality (2019 for Cupica and Utría: 2021 for Gorgona Island and Malpelo Island). For Cocos Island, mtORF sequence data generated from *Pocillopora* were incorporated into our analyses to assign mtORF types for that locality (Connelly et al., 2026). Altogether, our combined molecular dataset includes 384 colonies from 22 reef sites across ten ETP localities. Following the exclusion of 13 colonies without complete matching mtORF and ITS2 data, 371 colonies were kept for the descriptive host-symbiont association analyses.

**Figure 1.**
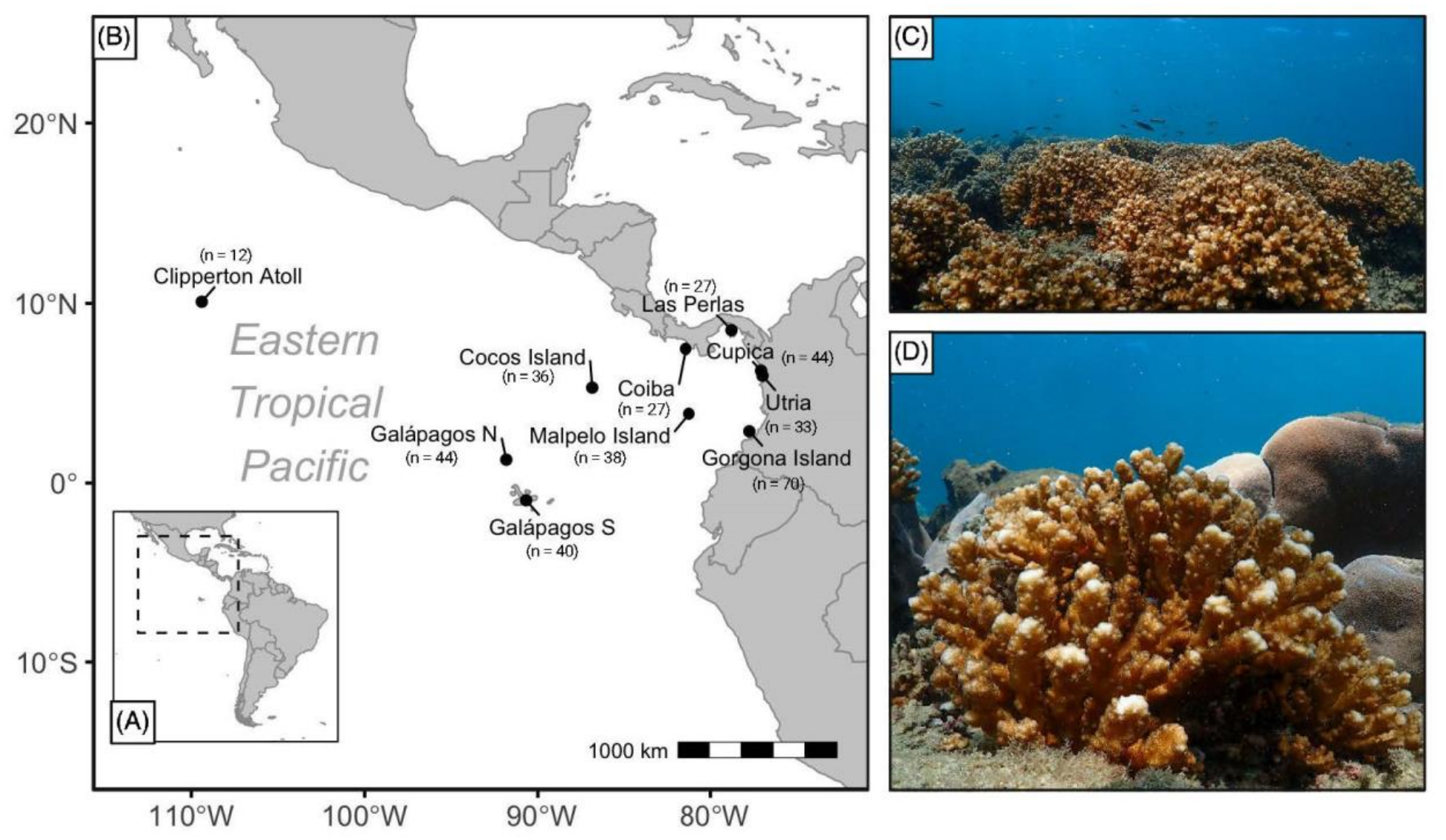
Sampling localities and field photographs of *Pocillopora* spp. in the ETP. (A) Map showing the Americas and (B) the ten sampling localities in the ETP. (C) Photographs of a coral reef with *Pocillopora* colonies in Las Perlas, Panama and (D) a close-up of a *Pocillopora* colony in situ in Las Perlas, Panama.

### Satellite environmental data

Environmental conditions were characterised using satellite-derived SST (°C) and two proxies for turbidity: surface chlorophyll-a (mg m⁻³) and Coloured Dissolved Organic Matter (CDOM: m⁻¹). CDOM was derived from remote-sensing reflectance (Rrs) at 443nm (adg_443). All datasets were downloaded from NASA’s publicly available Ocean Color Web (Aqua MODIS, Level 3 monthly composites, 4 km resolution) at each site for every locality (NASA Goddard Space Flight Center, 2002). Mean SST calculated from monthly averages spanning 2002-2025 was used to capture the long-term baseline thermal regimes experienced by coral populations instead of short-term thermal anomaly metrics such as degree heating weeks (DHW), which quantifies accumulated thermal stress over shorter timescales (Palacio-Castro et al., 2023).

### DNA extraction

DNA was extracted from *Pocillopora* lineage fragments using a phenol-chloroform protocol optimized for coral tissue, following previously established methods (Connelly et al., 2026; V. M. Glynn et al., 2025). Tissues were lysed by vortexing samples along with garnets and ceramic beads, followed by enzyme digestion with Proteinase K (final concentration of ∼0.13 mg/mL) at 65°C for 4 hours and treatment with 5μL RNase A at 37 °C for 30 min. Organic and aqueous phases were then separated using phenol:chloroform:isoamyl alcohol (25:24:1) and chloroform:isoamyl alcohol (24:1) in 5PRIME Phase Lock Gel Heavy tubes by centrifugation. DNA was precipitated by adding cold 3 M sodium acetate and isopropanol, pellets were washed with cold 80% ethanol, air-dried, and resuspended in 50 μL of UltraPure DNase/RNase-Free water. DNA quantity was measured using a Qubit 4 Fluorometer (Thermo Fisher Scientific, Waltham, MA, USA) and samples were checked for quality and phenol contamination using a NanoDrop One Spectrophotometer (Thermo Fisher Scientific, Waltham, MA, USA).

### *Pocillopora* identification

A ∼800 base pair (bp) region of the mtORF was amplified using Polymerase Chain Reaction (PCR) with primers FAT6.2_F_IL and RORF1_R_IL (Flot et al., 2008; Flot & Tillier, 2007). The mtORF marker gene is variable enough to identify ETP *Pocillopora* lineages (Connelly et al., 2026). However, it is not capable of resolving *P. capitata* from *P. meandrina*, as both are Type 1a. Analyses are therefore performed at the mtORF level, as it captures the broadest-level divergence between *P. capitata* / *P. meandrina* (Type 1a) and *P. lacera* (Type 3a) and admixed individuals (Type 3b) (Connelly et al., 2026). PCR was conducted in 11.5 µL reactions containing 10.5µL mastermix and 1 µL DNA. The mastermix consisted of 5.0 µL 2× Platinum Hot Start PCR Master Mix (Invitrogen, Thermo Fisher Scientific, USA), 5.1 µL nuclease-free water, and 0.2 µL of each of the forward and reverse primers (0.2 µM final concentration). PCR thermocycling conditions included an initial denaturation at 94 °C for 3 min: 35 cycles of 94 °C for 45 s, 50 °C for 1 min, and 72 °C for 1 min 30 s: and a final extension at 72 °C for 10 min. The product of the amplification of each sample was checked with gel electrophoresis and purified using SPRI Pure Beads (KAPA). Cleaned PCR products were prepared for Sanger sequencing in both forward and reverse direction using cycle sequencing with BigDye Terminator. For each direction, a reaction mix was used containing 6.25 μL nuclease-free water, 1.75 μL BigDye sequencing buffer, 0.5 μL primer, 0.5 μL BigDye, and 1 μL of cleaned PCR product. Cycle sequencing reactions were run with thermocycling conditions: 95 °C for 30 s, 50 °C for 30 s, 60 °C for 4 min, 35 cycles. After thermocycling, sequencing products were cleaned using Sephadex G-50 spin columns to remove excess dye terminators. Cleaned products were then sent for Sanger sequencing on an ABI 3730 Sequencer at the Naos Molecular Laboratory of the Smithsonian Tropical Research Institute (STRI) in Panama. Chromatograms of the forward and reverse strands were aligned, checked manually for quality, assembled into contigs and the consensus sequence of each contig extracted in Geneious Prime (v 2025.1.1). Consensus sequences were trimmed to 529 bp and compared against reference mtORF haplotypes (Connelly et al., 2026; Oury et al., 2023; Pinzón et al., 2013; Pinzón & LaJeunesse, 2011). Median-joining haplotype networks were created in R to visualize genetic relationships among samples and reference lineages (**see Appendix S2 in Supporting Information, Fig. S2.1**).

### Symbiodiniaceae community profiling

Symbiodiniaceae communities were characterised using high-throughput sequencing of the internal transcribed spacer 2 (ITS2) ribosomal DNA (rDNA) region. The ITS2 marker is widely used for Symbiodiniaceae community profiling and is a standard for diversity assessments due to its high taxonomic resolution and compatibility with the widely used SymPortal framework (Davies et al., 2023; Hume et al., 2019).

We amplified a ∼390 bp fragment of the ITS2 rDNA region using Symbiodiniaceae-specific primers ITS2-DINO (Pochon et al., 2001) and ITS2Rev2 (Stat et al., 2009). Amplification followed a dual-PCR workflow combining a locus-specific PCR to amplify the ITS2 rDNA fragment and an index PCR to add barcodes unique to each sample and sequencing adaptors. Locus-specific PCR were done in 12 µL reactions using 2×Platinum Master Mix and 1 µL DNA. Thermocycling settings were 94°C for 3 min followed by 35 cycles at 94°C for 45 s, 50°C for 1 min and 72 °C for 1.5 min, followed by a final extension at 72 °C for 10 min. Reactions were run in duplicate, and amplification was checked on 1.5% agarose gels. Pooled products were purified using SPRI Pure Bead (KAPA) and quantified with the Qubit dsDNA HS assay. Samples were normalised to 5 ng µL⁻¹ before indexing. Indexed PCR products were pooled, cleaned with beads, quantified by Qubit, and diluted to 10 ng µL⁻¹. The final library product was then sequenced on an Illumina MiSeq platform (v3 cartridge) at the Naos Molecular Laboratory of STRI.

Raw sequence data were uploaded on SymPortal to obtain “ITS2 type profiles”, which were assigned to Symbiodiniaceae lineages based on diagnostic marker sequences (Hume et al., 2019). ITS2 type profiles represent characteristic sets of ITS2 sequence variants (DIVs: Defining Intragenomic Variants) that consistently co-occur within a colony, and SymPortal uses these co-occurrence patterns to define lineage groups. Following established nomenclature (Hume et al., 2019; Millán-Márquez et al., 2024; Pinzón & LaJeunesse, 2011; Turnham et al., 2021), ITS2 type profiles dominated by the C1d variant were assigned to the lineage *Cladocopium pacificum*, ITS2 type profiles dominated by C42a, C42.2, other C42 variants were assigned to *Cladocopium latusorum*. ITS2 type profiles dominated by the D1 variant were assigned to *Durusdinium glynnii*. For subsequent symbiont community analyses, we used the SymPortal “majority ITS2 type profile” output for each colony, which represents the dominant ITS2 type profile detected in each sample and is recommended for between-sample comparisons (Hume et al., 2019).

### Coral physiology

Coral tissue was separated from the skeleton with an airbrush using 0.45 μm filtered seawater and then homogenized using a Tissue-Tearor homogenizer. The extraction volume per fragment was recorded, and subsamples of the homogenate were preserved in separate tubes for protein (200 μL), chlorophyll-a (2 mL) and for symbiont cell density estimations (200 μL), and stored at −20 °C. Skeletons were air-dried for 24 hours, then dipped in paraffin wax at 65 °C, and surface area calculated from the wax weight difference for data normalization (Veal et al., 2010).

Protein content was measured using a Bradford protein assay (Bio-Rad Laboratories) (Bradford, 1976). The Bradford reagent was diluted 1:5 with Milli-Q water. Standards (0-0.5 mg/mL) and 10 µL subsamples of tissue homogenate (run in triplicates) were mixed with 200 µL reagents in a 96-well plate, incubated for 5 min, and absorbance read at 595 nm on a microplate reader (BioTek Generation 5). Concentrations were calculated from the standard curve and normalised to coral surface area (mg protein cm⁻²).

Chlorophyll-a concentration was determined following the method described by Schmidt et al. (2011), adapted for use with a microplate reader with minor modifications. Subsamples of tissue homogenate were centrifuged at 8000*g* for 5 min at 4 °C to separate the host tissue fraction (supernatant) from the symbiont fraction (pellet). The supernatant was discarded, and the pellet resuspended in ethanol for pigment extraction at 4 °C for 24 hours in the dark. Extracts were centrifuged (5000 *g*), and 300 μL of supernatant (run in triplicates) were read at 660 nm and 750 nm (BioTek 800 TS). Absorbance at 750 nm was subtracted from 660 nm and chlorophyll-a calculated (Jeffrey & Humphrey, 1975). Values were normalised to extraction volume and surface area (µg chla / cm²).

For algal symbiont cell density, subsamples of tissue homogenate were centrifuged at 8000*g* for 5 minutes to pellet symbiont cells, re-suspended in 500 μL of filtered seawater, and homogenized. 10 μL (two replicates) were loaded onto a dual-chamber counting slide. Cells were counted using a Bio-Rad TC20 Automated Cell Counter, with cell gate 6-14 μm (Bio-Rad Laboratories, Inc., 2024). Cell densities were normalised to extraction volume and surface area (cells / cm^2^).

### Statistical analysis

Linear mixed-effects models (LMMs) were used to analyse the environmental and physiology data. Collinearity between predictor variables were checked using Pearson correlation coefficients and variance inflation factors (VIF). Surface chlorophyll-a was excluded as a predictor in the following analyses due to its strong correlation with CDOM, while SST, CDOM and sampling depth were kept as predictor variables. Model assumptions were evaluated using model diagnostics (plotted residuals vs. fitted values) to assess homogeneity of variance and QQ plots to assess normality (Zuur et al., 2009, 2010). (1) To test differences in environmental conditions across localities, LMMs were fitted separately for each SST, chlorophyll-a, and CDOM on monthly averages. Locality was included as a fixed effect, with site, month and year as random effects. The significance of the locality effect was tested using Type III Anova. (2) To test how environmental conditions influence coral physiology and whether responses differed among *Pocillopora* mtORF types, LMMs were fitted separately for protein biomass, chlorophyll-a concentration and algal symbiont cell density. Sampling depth was additionally included as a covariate to account for sampling depth ranges across localities. Initial models included SST, CDOM, depth, mtORF type and the interactions between mtORF type and each predictor variable as fixed effects, with site included as a random effect. Four residual variance structures (homogeneous variance, varIdent, varPower, varExp) were compared under restricted maximum likelihood (REML) using this full fixed-effects model with keeping site as a random effect. The variance structure with the lowest Akaike Information Criterion (AIC) was kept. The random-effects structure was not included in the model selection. With the selected variance structure fixed, nested fixed-effects models were compared using likelihood-ratio tests (LRTs) fitted under maximum likelihood (ML). Final selected models were refitted using REML.

To test whether symbiont community structure was associated with environmental conditions, distance-based redundancy analyses (dbRDA) was done on square-root transformed ITS2 type profile abundances with Bray-Curtis dissimilarities (Bakker, 2024; Legendre & Anderson, 1999). Analyses were done separately for each mtORF type. Mean SST, CDOM and depth were included as predictor variables, while surface chlorophyll-a was removed due to collinearity with CDOM. Model significance and individual predictor contributions were assessed using 9,999 permutations at site-level and marginal permutation tests. To assess whether Symbiodiniaceae community variability differed between *Pocillopora* mtORF types, differences in multivariate dispersion were tested using PERMDISP based on Bray-Curtis dissimilarities of square-root-transformed majority ITS2 type profiles at colony level. The dbRDA and PERMDISP analyses were based on a separately prepared Symbiodiniaceae community matrix comprising 374 colonies (284 mtORF Type 1 and 90 Type 3), whereas the descriptive host-symbiont analyses included 371 colonies (282 Type 1 and 89 Type 3).

Data was analysed in the R programming language (R Core Team, 2024). LMMs were fitted using the packages lme4 (function *lmer*) (Bates et al., 2015) and lmerTest (Kuznetsova et al., 2017) for environmental models, and the package nlme (function *lme*) (Pinheiro et al., 2025) for physiological models. Variance structures were used using the package nlme (functions *varIdent*, *varPower*, *varExp*) (Pinheiro et al., 2025). Model comparisons were done using R core functions (*anova*, *logLik*, *update*), and post-hoc pairwise comparisons were done using the package emmeans (Lenth, 2025). Multivariate analyses were done using the package vegan (functions *vegdist* for Bray-Curtis dissimilarities, *capscale* for the dbRDA, *anova.cca* for the permutation tests, and *betadisper* for multivariate dispersion tests) (Oksanen et al., 2025). ChatGPT (Open AI, model GPT-4o 2025/2026) was used in data analysis for code development and debugging, and for a clearer organization of coding files. All A-assisted code was checked and reviewed, and where necessary, modified by the author. At no stage were personal data, study data or otherwise sensitive information processed by the artificial intelligence.

## Results

### Satellite environmental data

Clear spatial gradients were observed across the ETP for all three environmental variables (**Fig. 2**). Mean monthly SST, chlorophyll-a, and CDOM were significantly different between localities (all *p* < 0.001, **see Appendix S1, Table S1.1**). Mean monthly SST were highest along the coast of Central America and decreased towards the Galápagos, particularly in the southern islands (**Fig. 2A,B**). The warmest SST was at Coiba Island (29.25 °C) and Utría (29.01 °C) and the coolest SST at Galápagos South (23.94 °C) and Galápagos North (25.79 °C). Tukey comparisons confirmed that the Galápagos South was significantly cooler than all other localities (**Table S1.2**) Together, these data confirm that the sampled localities span a broad environmental gradient across the ETP. Chlorophyll-a and CDOM showed similar spatial patterns (**Fig. 2C-F**), with higher values at coastal localities and lower values at more oceanic localities (**Table S1.2**). The highest chlorophyll-a concentrations were observed in Gorgona (1.31 mg m⁻³) and Las Perlas (1.22 mg m⁻³) and the lowest values in Clipperton Island (0.14 mg m⁻³) and Cocos Island (0.15 mg m⁻³). CDOM followed the same pattern, with the highest values at Gorgona Island (0.0467 m⁻¹) and Las Perlas (0.0431 m⁻¹) and the lowest at Clipperton Island (0.0081 m⁻¹) and Cocos Island (0.0075 m⁻¹) and (**Table S1.2**).

**Figure 2.**
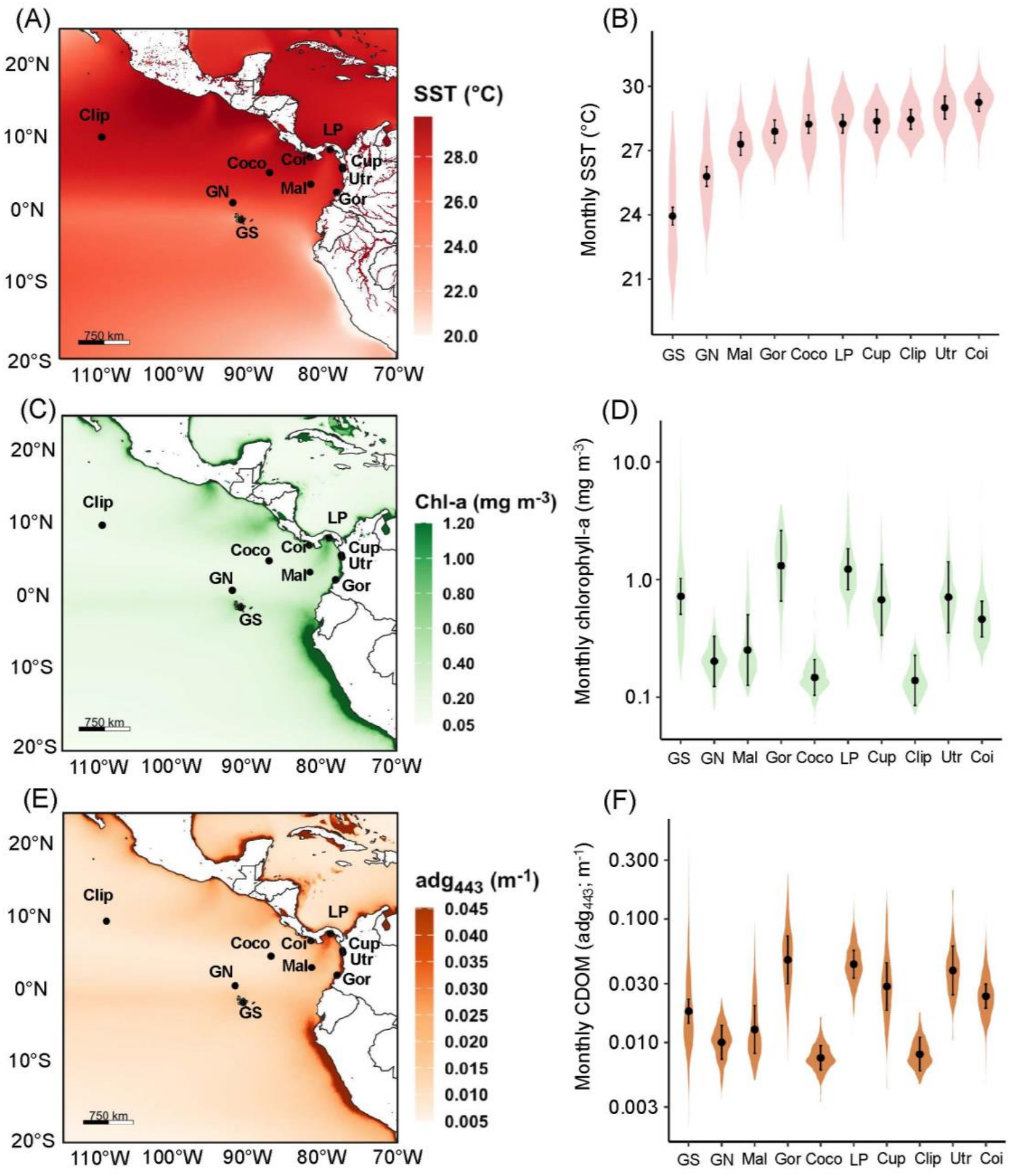
Environmental gradients across localities in the Eastern Tropical Pacific. (A, C, E) Maps show locality-level observed mean values. (B, D, F) Violin plots show the distribution of observed monthly values (shaded area) for each locality with black points indicating model-fitted mean values and error bars representing 95% confidence intervals (CI). (A–B) represent sea surface temperature (SST, °C), (C–D) show chlorophyll-a concentrations (mg m⁻³), and (E–F) show coloured dissolved organic matter (CDOM: adg₄₄₃, m⁻¹). Localities are Las Perlas (LP), Coiba Island (Coi), Utría Inlet (Utr), Cupica (Cup), Gorgona Island (Gor), Malpelo Island (Mal), Cocos Island (Coco), Galápagos North (GN), Galápagos South (GS), and Clipperton Island (Clip). Satellite data was derived from NASA Ocean Colour Web AQUA Modis products (2002-2025).

### Distribution of *Pocillopora* lineages

The combined molecular dataset comprised 384 colony records, including 163 from the newly sampled ETP localities, 185 from the Colombian Pacific (Millán-Márquez et al., 2024), and 36 from Cocos Island (Connelly et al., 2026). Following the exclusion of 13 colonies without matching mtORF and ITS2 data, 371 colonies were retained for the coral-lineage distribution and dominant-symbiont summaries (150, 185 and 36 colonies from the respective sources; **Fig. 3**).

**Figure 3.**
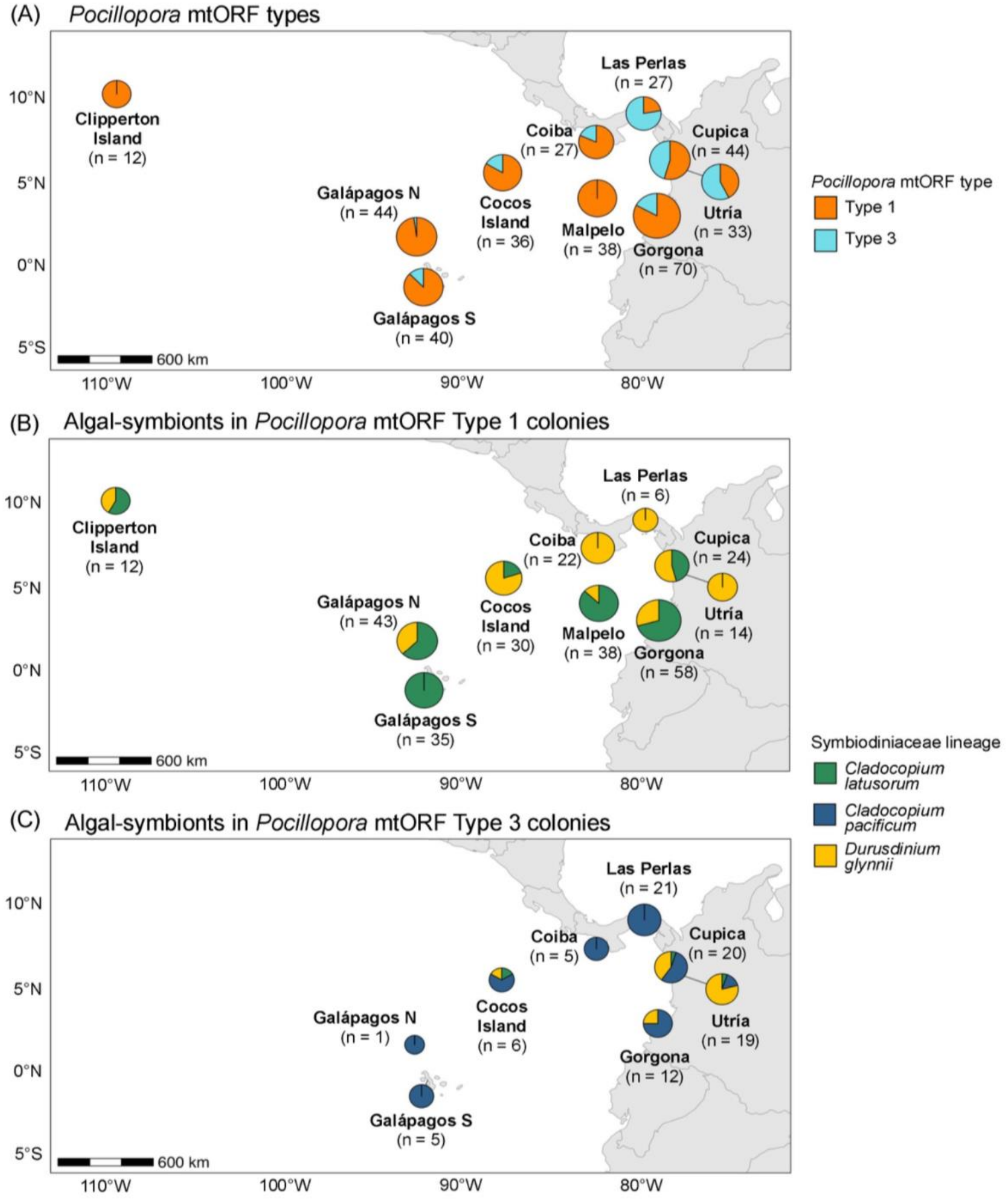
Distribution of *Pocillopora* mtORF types and associated Symbiodiniaceae lineages across the Eastern Tropical Pacific. (A) Pie charts show the proportion of *Pocillopora* mtORF Type 1 and Type 3 colonies at each locality. (B–C) Pie charts show the proportion of dominant Symbiodiniaceae lineages (*Cladocopium latusorum, C. pacificum* and *Durusdinium glynnii)* within colonies of Type 1 and Type 3 colonies, respectively. Pie chart areas are proportional to the sample sizes of each locality and are scaled independently within each panel. Sample sizes (n) are indicated for each locality.

The final alignment comprised 529 nucleotide sites, including 13 variable positions and no gaps (**Fig. S2.1**), and resolved a total of three haplotypes (unique sequences). The three haplotypes corresponded to the mtORF Type 1a (ORF27), Type 3a (ORF46), and Type 3b (ORF47) (**Fig. S2.1**). For the coral-lineage distribution and dominant-symbiont community summaries (**Fig. 3**), thirteen samples were removed due to low quality or lack of matching ITS2 and mtORF data) leaving 371 colonies for the coral-lineage distribution and dominant-symbiont summaries. Type 1a was the most frequent (282 colonies), followed by Type 3a (84 colonies) and Type 3b (5 colonies). As types 3a and 3b differ by only a few nucleotide substitutions and form a closely related lineage (Connelly et al., 2026) (**Fig. S2.1**), they were combined as Type 3 in subsequent analyses. Under this grouping, 282 colonies were classified as Type 1 and 89 colonies as Type 3 (**Fig. 3A**). Type 1 was dominant at most localities, occurring exclusively at Clipperton Island (100 %) and Malpelo (100 %) and representing most corals at Galápagos North (98 %), Galápagos South (88 %), Gorgona (83 %), Coiba Island (82 %), Cocos Island (83 %), and Cupica (55 %). Type 3 was most common at Las Perlas (78 %) and Utría (58 %).

### Distribution of Symbiodiniaceae lineages

Algal symbiont communities within coral colonies were dominated by one of three Symbiodiniaceae lineages: *Cladocopium latusorum* (n = 163), *Durusdinium glynnii* (n = 149), and *Cladocopium pacificum* (n = 59). *Pocillopora* mtORF Type 1 colonies hosted symbiont communities dominated by either *D. glynnii* or *C. latusorum* (**Fig. 3B**). While *Pocillopora* mtORF Type 3 colonies were dominated by either *D. glynnii, C. pacificum* or *C. latusorum* (**Fig. 3C**). Clear spatial patterns in algal symbiont dominance were observed among localities. *Pocillopora* mtORF Type 1 colonies were dominated by *D. glynnii* at the continental localities Las Perlas (100 %), Coiba Island (100 %), Utría (100 %), and Cupica (54.2 %), and at the oceanic locality Cocos Island (80 %). In contrast, *C. latusorum* dominated *Pocillopora* mtORF Type 1 colonies at the oceanic localities Galápagos South (100%), Malpelo (86.8 %), Galápagos North (62.8 %) and Clipperton Island (58.3%), as well as at the continental locality Gorgona (70.7 %). *Pocillopora* mtORF Type 3 colonies were generally dominated by *Cladocopium* lineages across most localities. *Cladocopium pacificum* was the dominant algal symbiont in Type 3 corals at Cocos Island (66.7%), Coiba Island (100 %), Galápagos North (100 %), Galápagos South (100 %), Gorgona (75 %), and Las Perlas (100 %) and Cupica (55.0%). *C. latusorum* occurred at relatively low frequencies in Type 3 corals at Cupica (5 %), Utría (5.3 %) and Cocos Island (16.7 %). *Durusdinium glynnii* dominated most Type 3 colonies at Utría (78.9 %) and occurred at lower frequencies at Cupica (40 %), Gorgona (25 %), and Cocos Island (16.7 %).

### Environmental effects on symbiont community structure

The dbRDA showed that temperature had a significant effect on *Pocillopora* mtORF Type 1 algal symbiont communities (*p =* 0.0007), whereas CDOM and sampling depth did not (**Fig. 4, Table S2.3**). For Type 3, neither SST, CDOM nor depth significantly explained variation in algal symbiont community structure (**Table S2.3**). The multivariate dispersion test showed that algal symbiont communities associated with Type 1 were slightly more dispersed on average than Type 3 (**Table S2.3**).

**Figure 4.**
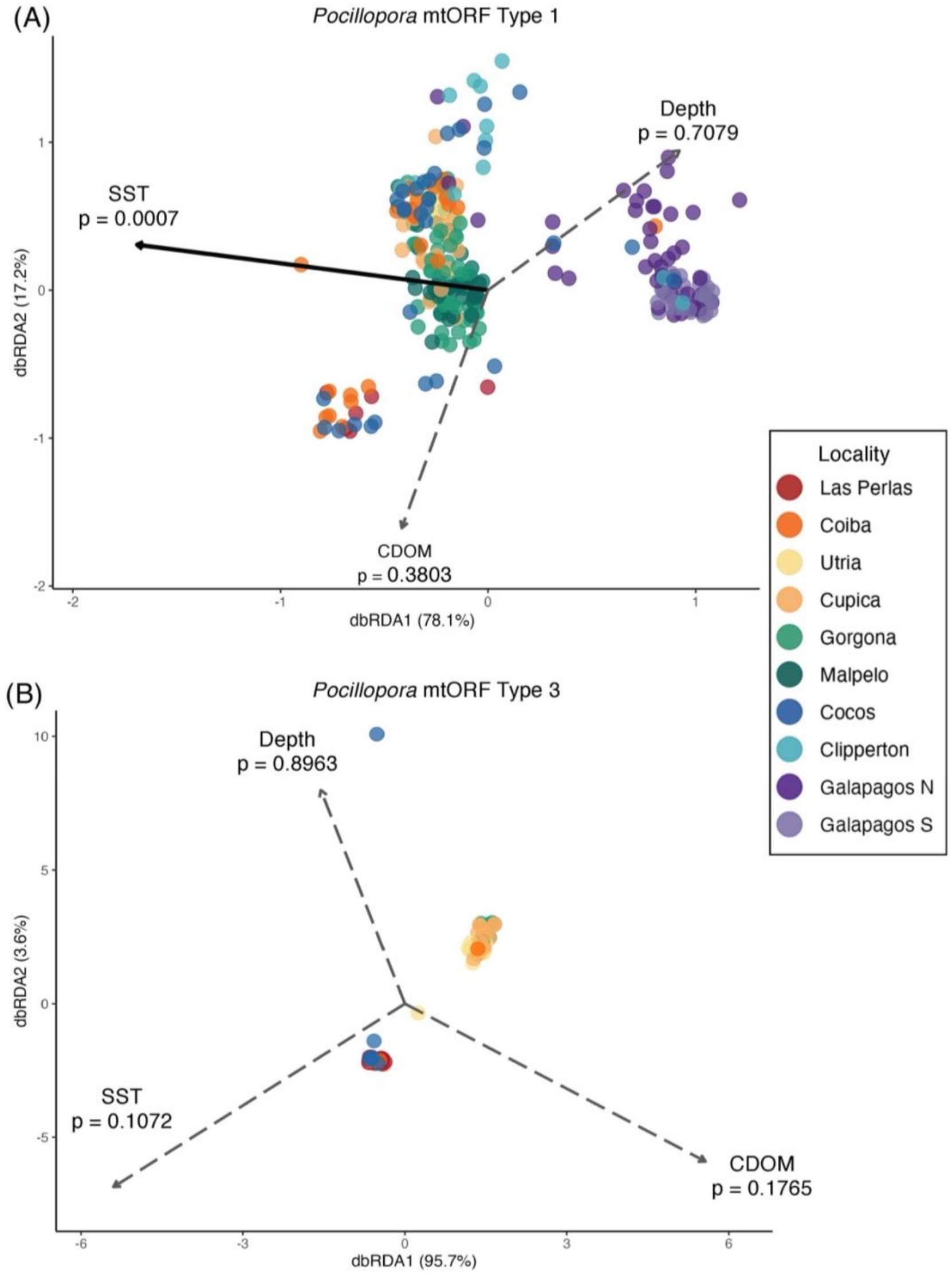
Influence of environmental factors on Symbiodiniaceae community structure based on majority ITS2 type profiles. Distance-based redundancy analyses (dbRDA) were computed using Bray-Curtis dissimilarities separately for (A) *Pocillopora* mtORF Type 1 and (B) Type 3. Points are coloured by locality. Vectors show the direction and strength of sea surface temperature (SST), coloured dissolved organic matter (CDOM) and sampling depth, with solid lines indicating significant effects (*p* < 0.05) and dashed lines non-significant effects (*p* > 0.05).

### Coral physiology

Of the 127 *Pocillopora* colonies initially included in the physiological dataset, 115 were retained for protein biomass and chlorophyll-a analyses (88 mtORF Type 1 and 27 Type 3), and 114 for symbiont cell density (88 Type 1 and 26 Type 3), following exclusion of samples with missing molecular or physiological data. Among colonies with complete measurements for all three responses and identified dominant symbionts, Type 1 was associated with *Cladocopium latusorum* (55.3%; n = 47) or *Durusdinium glynnii* (44.7%; n = 38), whereas Type 3 was exclusively associated with *Cladocopium pacificum* (n = 25).

During model selection for each physiological response, varPower (∼fitted) had the lowest AIC among the alternative residual variance structures (**see Appendix S3, Table S3.6**) and was kept for the subsequent fixed-effect selection (**Table S3.7**). With this variance structure fixed, likelihood-ratio tests kept the SST x mtORF type interaction for all three physiological responses, and excluded the CDOM, sampling depth and their interactions with mtORF type from the final models (**Table S3.7**).

Protein biomass decreased significantly with increasing SST in both Type 1 (*p* = 0.0044) and Type 3 corals (*p* = 0.0106), with a significantly steeper decline in Type 3 (SST x mtORF interaction: *p* = 0.0156) (**Fig 5B**). Chlorophyll-a concentration also declined significantly with increasing SST in both Type 1 (*p* = 0.0001) and Type 3 (*p* = 0.0003), with the decline again being significantly steeper in Type 3 corals (SST x mtORF interaction: *p* = 0.0003) (**Fig. 5E**). Symbiont cell density also declined significantly with increasing SST in both Type 1 (*p* = 0.0026) and Type 3 (*p* < 0.0008), with the decline once again being significantly steeper in Type 3 (SST x mtORF interaction: *p* = 0.0003) (**Fig. 5H**). Neither CDOM nor sampling depth were kept in the final models as they did not significantly affect any of the physiological responses. The relationships between CDOM and physiological responses are shown for descriptive purposes (**Fig. 5C, F, I**).

**Figure 5.**
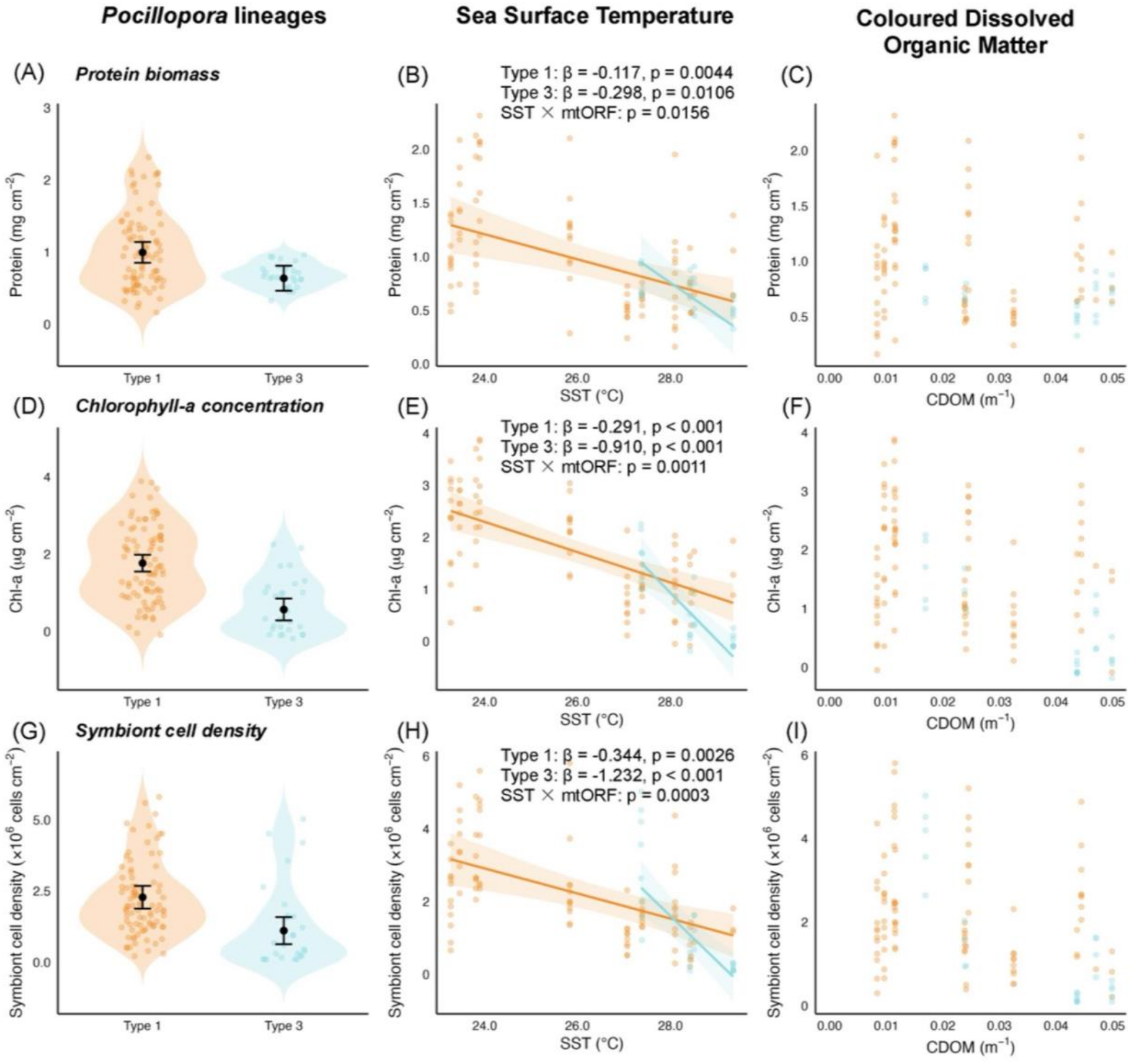
Effects of sea surface temperature (SST) and coloured dissolved organic matter (CDOM) on physiological traits of *Pocillopora* colonies. Linear mixed effects models (site as random factor) were used to test the effect of environmental factors on (A–C) protein content, (D– F) chlorophyll-a, and (G–I) algal symbiont cell density. Coloured dots represent observed values, while black points indicate model-fitted mean values with error bars representing 95% confidence intervals (CI) of model predictions. Estimated marginal means are presented with standard deviations. Solid lines show significant relationships and coloured lines show significant SST x *Pocillopora* mtORF type interactions. Protein biomass and chlorophyll-a analyses included 88 Type 1 and 27 Type 3 colonies, while symbiont cell density analyses included 88 Type 1 and 26 Type 3 colonies. CDOM panels (C, F, I) show observed values for visualisation only, as CDOM was not retained in the final models.

## Discussion

Predicting coral responses to climate change requires understanding how coral-algae symbioses are structured and function across natural environmental gradients. Our results show that, across the ETP, temperature strongly influences coral physiology, but its role in structuring symbiont communities differs between *Pocillopora* lineages. These results identify temperature as an important driver of coral-symbiont structure and functioning across the ETP.

### Temperature structures symbiont communities differently across host lineages

In Type 1 corals, *Durusdinium glynnii* dominated symbiont community structure in warmer environments (Las Perlas, Coiba Island, Utría, Cupica, Cocos Island) whereas *Cladocopium latusorum* dominated assemblages in cooler reefs (Malpelo, the Galápagos, Clipperton Island). This is consistent with previous studies showing that corals in warmer and more variable environments tend to preferentially associate with *Durusdinium* lineages (A. C. Baker et al., 2004; Cunning & Baker, 2020; Stat & Gates, 2011). Symbionts in the genus *Durusdinium* have often been considered relatively heat-tolerant due to traits like higher photosynthesis optimum temperatures, better light dissipation, lower production of reactive oxygen species and stronger heat-shock protein responses (Fisher et al., 2012; Hoadley et al., 2016, 2019; Levin et al., 2016). The higher thermotolerance of *Durusdinium* remains nevertheless highly debated, as recent field studies show that *Cladocopium* lineages can also persist and perform well at warm temperatures depending on local conditions and coral identity (Kemp et al., 2023; Palacio-Castro et al., 2023), which our data for Type 3 also support. Symbiont communities in this lineage were largely dominated by *Cladocopium pacificum* across localities, including at warmer sites where *Durusdinium* would be expected to dominate suggesting that symbiont composition does not simply track environmental conditions. However, *D. glynnii* was prevalent in mtORF Type 3 corals at continental localities in Colombia (Cupica, Utría, Gorgona) suggesting that additional environmental factors not measured here may promote this association in specific contexts. For example, short-term studies have shown that higher inorganic nutrient levels can result in shifts toward stress-tolerant symbionts like *Durusdinium*, possibly due to changes in nitrogen and carbon balance within the holobiont (Baker et al., 2013; Morris et al., 2019; Wiedenmann et al., 2013). Depth may also shape Symbiodiniaceae community structure through associated changes in light attenuation, temperature and other factors (De Souza et al., 2022, 2023). However, sampling depth was not significantly associated with symbiont community structure in either mtORF type.

### Temperature influences coral physiology, with more pronounced responses in Type 3

In both *Pocillopora* mtORF types, protein content, chlorophyll-a concentration and symbiont cell density all declined significantly with temperature (**Fig. 5**, **Table S3.8**). Warmer environments have been linked to stress on the symbiont photosynthetic machinery, including reduced PSII efficiency and increased ROS production, which can lower symbiont densities and chlorophyll-a content per symbiont cell (Jones et al., 1998; Jones & Berkelmans, 2011; Weis, 2008). These changes, together with higher metabolic costs and reduced carbon transfer from symbionts (Rädecker et al., 2021) may limit the energy available to maintain tissue biomass. Under such conditions, corals may rely more heavily on heterotrophic feeding to meet their energetic demands as suggested by studies showing increased dependence on particulate organic matter in warmer, low-productivity environments (Anthony & Fabricius, 2000; Grottoli et al., 2006; Houlbrèque & Ferrier-Pagès, 2009). Although we did not measure heterotrophy here, shifts in trophic strategy may contribute to variation in physiological responses across environments according to their availability. Importantly, while SST was consistently associated with all three physiological traits, CDOM and sampling depth showed no significant influence, suggesting that temperature may play a particularly important role in shaping physiological variation in *Pocillopora* across localities.

Although both *Pocillopora* lineages showed similar overall responses, these declines were more pronounced in mtORF Type 3 (**Fig. 5**, **Tables S3.7 and S3.8**). While this remains to be tested, differences in symbiont associations between host lineages may contribute to these patterns. In our physiological dataset, symbiont communities in *Pocillopora* mtORF Type 3 colonies were exclusively dominated by *C. pacificum*, whereas those in Type 1 colonies were either dominated by *C. latusorum* (55%) or *D. glynnii* (45%). Previous studies have shown that host-symbiont combinations can influence physiological responses to temperature (Baker, 2003; Nitschke et al., 2022) although the relative importance of host versus symbiont identity remains unresolved. For instance, it was proposed that the potential thermotolerance of *Durusdinium* may come with physiological trade-offs, including lower carbon translocation, lower energy storage and altered reproduction (Cunning et al., 2015; Jones & Berkelmans, 2011). More recent studies suggest that such trade-offs may depend not only on symbiont identity, but also on the host-symbiont pairing and environmental context (Hoadley et al., 2019; Kemp et al., 2023). While we did not explicitly test symbiont effects or trade-offs here, the host lineage-specific physiological differences we observed highlight the importance of considering both coral and symbiont identity when interpreting variation in thermal sensitivity. More balanced sampling within *Pocillopora* species where both genera *Cladocopium* and *Durusdinium* occur will be important for assessing the relative roles of coral host and algal symbiont in shaping responses to changing temperatures. In addition, at Clipperton Island, internal waves occasionally brought cooler water to the sampling depth (Foreman et al., 2024). We cannot be certain how such short-term temperature fluctuations may have contributed to variation in coral-physiology (Castrillón-Cifuentes et al., 2023) these fluctuations are not captured by the long-term satellite-derived SST used here.

### Turbidity showed no detectable effect on symbiont community structure nor physiology

In contrast to the strong effects of temperature on symbiont community structure and physiology, turbidity showed no detectable effect on symbiont structure nor on coral physiology. Here, turbidity was represented by CDOM and surface chlorophyll-a, but chlorophyll-a was excluded from the models due to strong collinearity with CDOM. Importantly, both CDOM and surface chlorophyll-a can fluctuate rapidly at fine spatial and temporal scales (D’Croz & O’Dea, 2007), and previous work shows that such short-term shifts can influence the functioning of coral-algal symbioses (DiPerna et al., 2018; Fabricius, 2005; Fiedler & Lavín, 2017; Morris et al., 2019). Such variability is not captured by regional-scale analyses, which may explain why no effect was detected here. Although CDOM did not show a direct effect on neither symbiont community structure nor coral physiology, it may still influence coral strategies indirectly. Higher CDOM and chlorophyll-a often occur in upwelling regions that increase productivity in the ETP, increasing plankton and particulate organic matter in surface waters (D’Croz & O’Dea, 2007; Fiedler & Lavín, 2017). This can increase food availability and favour greater heterotrophy in turbid, productive environments, in contrast to the more autotrophic strategies typical of clearer, nutrient-poor waters. For example, *Pocillopora meandrina* showed increased heterotrophic feeding in areas with higher surface chlorophyll-a concentrations across five Pacific islands, linking productivity to shifts in trophic strategies (Fox et al., 2018). Such trophic plasticity may allow *Pocillopora* to maintain energy balance across contrasting environments in the ETP. However, whether *Pocillopora* mtORF Type 1 and Type 3 differ in their feeding strategies remains to be tested, and future studies could examine how heterotrophic versus autotrophic strategies vary between hosts across environments.

### Implications for the distribution of coral lineages and their vulnerability to environmental change

Taken together, our results show that temperature is associated with symbiont community structure and coral physiology in different ways across the two *Pocillopora* lineages. In Type 1, symbiont community structure shifts across environmental gradients in response to temperature, suggesting a broader range of symbiont associations whose communities are significantly structured by temperature. Additionally, the greater stability of physiological indicators in Type 1 suggests that they maintain functions across heterogeneous environments. In contrast, Type 3 corals host a narrower set of symbiont types, and they exhibit steeper declines in protein content, chlorophyll-a concentrations and symbiont cell densities driven by temperature. However, because Type 3 corals occur primarily toward the warmer end of the sampled temperature range, its absence from cooler sites should not be interpreted as evidence of a higher susceptibility to cold temperatures. Alternative explanations, including historical biogeography, dispersal limitation, local adaptation, or other environmental filters, may also constrain its distribution (Romero-Torres et al., 2017). These findings suggest that responses to ocean warming will likely depend on complex interactions among coral lineage, symbiont community structure dynamics and local environmental context. This is consistent with recent work in the ETP showing that coral thermotolerance is shaped by symbiont community composition and environmental history (Glynn et al., 2025). Future studies combining experimental manipulations and broader field surveys will be needed to disentangle these relative contributions.

## Author contributions

Lisa A. Zimmermann: investigation: formal analysis: writing - original draft. Sonia Bejarano: supervision: review and editing. Michael T. Connelly: investigation: review and editing. Sean Connolly: investigation: review and editing. Laura F. B. Marangoni: investigation: review and editing. Inti Keith: investigation: review and editing. Juan José Alvarado: investigation: review and editing. Cindy Fernández García: investigation: review and editing. Nicolas N. Duprey: investigation: review and editing. Alan D. Foreman: investigation: review and editing. Ana M. Millán-Marquéz: investigation: review and editing. Dana A. Velasco-Montoya: investigation: review and editing. Fernando A. Zapata: investigation: review and editing. Matthieu Leray: conceptualization: investigation: supervision: review and editing.

## Permits

Sample collection in Panama was done under research permits from the Ministry of the Environment of Panama (ARB/ARG-093-2022 and ARB/ARG-090-2022). The Ministry of the Environment and Energy of Costa Rica granted permit R-020-2021-OT-CONAGEBIO, and the Ministry of Ecuador and the Galapagos National Park granted permits (MAATE-DNB-CM-2023-0291and PC-31-24). Access to Clipperton Island was granted by the Ministère des Affaires Étrangères et de l’Europe (permit 2022-0492952) and by the Haut Commissaire de Polynésie Francaise (permit HC/1840/CAB/CD). Fieldwork in the Colombian Eastern Pacific was funded and permitted as described in (Millán-Márquez et al., 2024).

## Acknowledgements

We thank David Kline for helping with the collection of samples in Cocos Island, Eunice Tapia in Las Perlas, and Anabell Cornejo, Helio Quintero, Andrew Sellers, and Marianela Camarena in Coiba Island. We thank María Chacón and Tess Morelli of the Symbiosis and Resilience Laboratory, Anabell Cornejo, Eunice Tapia, Angélica E. Estrada, Mariana Fernàndez, and Marianela Camarena from the Rohr Reef Resilience team, and Marta Vargas, Mayra Lemus, and Eyda Gómez from the Ecological and Evolutionary Genomics Laboratory at the Smithsonian Tropical Research Institute (STRI) for their support and guidance in the lab. This publication is contribution number 2845 of the Charles Darwin Foundation for the Galápagos Islands

## Data Accessibility Statement

The data and R Markdowns of this study have been deposited in the Dryad Digital Repository at https://doi.org/10.5061/dryad.cnp5hqcnw.

