## Supplementary Information for "Temperature Shapes a Dominant Coral-Algal Symbiosis across the Eastern Tropical Pacific"

**Appendix S1. –** Environmental variation across Eastern Tropical Pacific localities

**Table S1.1. Results from linear mixed-effects models testing differences in environmental variables in the ETP.** Satellite-derived monthly data were used for sea surface temperature (SST), chlorophyll-a, and coloured dissolved organic matter (CDOM). Locality was included as a fixed effect, with site, month, and year fitted as random effects.

| **Variable** | **Effect** | **Degrees of Freedom** (numerator) | **Degrees of Freedom** (denominator) | **F** | ***p*** |
| --- | --- | --- | --- | --- | --- |
| SST (°C) | Locality | 9 | 13.04 | 224.13 | <0.001 |
| Chlorophyll-a (log10) | Locality | 9 | 13.01 | 13.16 | <0.001 |
| CDOM (log10) | Locality | 9 | 13.16 | 20.60 | <0.001 |

**Table S1.2. Tukey post-hoc pairwise comparisons among localities for environmental variables in the ETP.** For each variable (sea surface temperature (SST), chlorophyll-a and coloured dissolved organic matter (CDOM)) the five strongest contrasts are shown, ranked by the absolute z-value. Effect sizes are presented as raw differences (SST) or log₁₀ differences (chlorophyll-a and CDOM). In total, 31 significant pairwise comparisons were detected for SST, 18 for chlorophyll-a, and 23 for CDOM (p < 0.05), of which only the top five per variable are presented here.

| **Variable** | **Contrast** | **Effect** | **Standard Error** | **z** | ***p*** |
| --- | --- | --- | --- | --- | --- |
| SST | Coiba Island – Galápagos South | 5.311 | 0.139 | 38.27 | <0.001 |
| SST | Cocos Island – Galápagos South | 4.297 | 0.139 | 30.96 | <0.001 |
| SST | Las Perlas – Galápagos South | 4.316 | 0.150 | 28.79 | <0.001 |
| SST | Galápagos South – Clipperton Island | -4.517 | 0.170 | -26.58 | <0.001 |
| SST | Utría Inlet – Galápagos South | 5.068 | 0.220 | 22.99 | <0.001 |
| Chlorophyll-a | Las Perlas – Cocos Island | 0.921 | 0.116 | 7.91 | <0.001 |
| Chlorophyll-a | Las Perlas – Clipperton Island | 0.946 | 0.139 | 6.79 | <0.001 |
| Chlorophyll-a | Cocos Island – Galápagos South | -0.690 | 0.108 | -6.40 | <0.001 |
| Chlorophyll-a | Las Perlas – Galápagos North | 0.783 | 0.139 | 5.63 | <0.001 |
| Chlorophyll-a | Gorgona Island – Cocos Island | 0.950 | 0.170 | 5.57 | <0.001 |
| CDOM | Las Perlas – Cocos Island | 0.758 | 0.075 | 10.17 | <0.001 |
| CDOM | Las Perlas – Clipperton Island | 0.728 | 0.089 | 8.17 | <0.001 |
| CDOM | Gorgona Island – Cocos Island | 0.793 | 0.109 | 7.26 | <0.001 |
| CDOM | Coiba Island – Cocos Island | 0.499 | 0.069 | 7.23 | <0.001 |
| CDOM | Las Perlas – Galápagos North | 0.633 | 0.089 | 7.11 | <0.001 |

**Appendix S2. –** *Pocillopora*-Symbiodiniaceae association patterns

**Patterns in symbiont community structure in *Pocillopora* lineages**

A total of 96 ITS2 type profiles were found across all *Pocillopora* colonies. For symbiont community structure analyses, the ITS2 majority type profile, representing the most abundant ITS2 sequence variant within each colony, was used. Across all samples, 35 majority ITS2 profiles were found: 20 exclusive to *Pocillopora* mtORF Type 1, eight to *Pocillopora* mtORF Type 3, and seven shared between lineages. The PCoA showed the separation of symbiont community structure between the two *Pocillopora* mtORF types, with some overlap (**Fig. S2.3, panel A**). The ITS2 profiles most strongly correlated with the ordination were D1 (*D. glynnii*: r² = 0.956), C42a (*C. latusorum*: r² = 0.928), and C1d (*C. pacificum*: r² = 0.440). Profiles D1 (*D. glynnii*) and C42a (*C. latusorum*) pointed towards *Pocillopora* mtORF Type 1, while C1d (*C. pacificum*) pointed towards *Pocillopora* mtORF Type 3. The boxplot showed that *Pocillopora* mtORF Type 3 had a wider range and higher median distance to the centroid, with some colonies differing strongly in their symbiont communities (**Fig. S2.3, panel B**). However, the multivariate dispersion test indicated that symbiont communities associated with *Pocillopora* mtORF Type 1 were slightly more dispersed on average (**Fig. S2.3**), suggesting a small significant difference in within-lineage variability.

**Patterns in symbiont community structure across localities**

Symbiont community structure differed across localities within both *Pocillopora* mtORF types (**Fig. S2.4**). In *Pocillopora* mtORF Type 1, colonies from oceanic localities (Cocos Island, Clipperton Island, Galápagos) formed a distinct, compact cluster, while colonies from continental localities overlapped on PCoA ordinations. The symbiont profiles most strongly correlated with the ordination were D1 (*D. glynnii*: r² = 0.98), C42a (*C. latusorum*: r² = 0.93), and C42a/C1/C42.2 (*C. latusorum*: r² = 0.32). The C42a vector pointed towards the Galápagos cluster, indicating higher abundance of *C. latusorum*, whereas D1 and C42a/C1/C42.2 represented broader continental-oceanic occurrences. In *Pocillopora* mtORF Type 3, colonies also grouped by locality, particularly across the continental Las Perlas, Coiba Island, and Utría, which formed clearer clusters. The profiles most correlated with the ordination were C1d (*C. pacificum*: r² = 0.99), D1 (*D. glynnii*: r² = 0.98), and C1/C1d (*C. pacificum*: r² = 0.47). The C1d vector pointed toward Las Perlas, Coiba, and Utría, indicating higher abundances of *C. pacificum* in these reefs, while D1 and C1/C1d were associated with Utría, Cupica, and Gorgona, showing more mixed symbiont communities.

**Flexibility in *Pocillopora*-Symbiodiniaceae associations**

Both host lineages associated with *Cladocopium* and *Durusdinium*, but differed in their extent of host-flexibility, defined as the ability of a host to associate with different symbionts (Baker, 2003; Baker et al., 2004). Such host-flexibility can broaden a coral’s environmental ranges and increase resilience to environmental variability (Baker, 2003; Baker et al., 2004; Putnam et al., 2012; Zarate et al., 2024). *Pocillopora* mtORF Type 1 showed higher variability *on average* in symbiont community composition (**Table S2.3**), suggesting a more flexible strategy. By contrast, mtORF Type 3 was more consistently associated with *C. pacificum*, showing a more specialised association that may have restricted its distribution in the ETP. From the symbiont’s side, we also observed symbiont-specificity, which refers to a symbiont lineage that is consistently hosted by the same host lineage across environments (Silverstein et al., 2012) . Here, *C. latusorum* dominated symbiont communities almost exclusively in *Pocillopora* mtORF Type 1 colonies, and *C. pacificum* exclusively in Type 3 colonies. Such specific host-symbiont pairings may likely occur through niche matching and co-diversification, where compatible traits are favoured in certain environments (Johnston et al., 2022; Turnham et al., 2021). Together these findings support that flexibility within host-symbiont associations act on a spectrum rather than fixed categories of specialists versus generalists (Millán-Márquez et al., 2024; Silverstein et al., 2012).

**Table S2.3.** **Multivariate analyses of Symbiodiniaceae community structure among *Pocillopora* mtORF types.** (A) Distance-based redundancy analysis (dbRDA) model summaries showing the sample size, number of ITS2 type profiles, adjusted R2 and overall model significance based on permutation tests. (B) dbRDA term tests of the effects of environmental variables mean sea surface temperatures (SST mean) and mean coloured dissolved organic matter (CDOM mean) on community structure. (C) Multivariate dispersion (PERMDISP) tests comparing the dispersion of algal symbiont communities between mtORF types. (D) Collinearity among environmental predictors included in the site-level dbRDA models for each *Pocillopora* mtORF type. Pearson correlation coefficients (r) describe pairwise relationships among SST, CDOM and sampling depth, while variance inflation factors (VIF) assess multicollinearity among predictors.

(A) dbRDA model summary

| **mtORF type** | **Model** | **n sites** | **n colonies represented** | **n profiles** | **Adjusted R²** | ***p*** |
| --- | --- | --- | --- | --- | --- | --- |
| Type 1 | SST + CDOM + depth | 21 | 284 | 23 | 0.227 | 0.0013 |
| Type 3 | SST + CDOM + depth | 13 | 90 | 10 | 0.074 | 0.2773 |

(B) Marginal dbRDA term tests

| **mtORF type** | **Predictor** | **F** | ***p*** |
| --- | --- | --- | --- |
| Type 1 | SST | 5.202 | 0.0007 |
| Type 1 | CDOM | 1.044 | 0.3803 |
| Type 1 | Depth | 0.601 | 0.7079 |
| Type 3 | SST | 2.352 | 0.1072 |
| Type 3 | CDOM | 1.675 | 0.1765 |
| Type 3 | Depth | 0.149 | 0.8963 |

**Table S2.3.** *continued*

(C) Multivariate dispersion between mtORF types

| **mtORF type** | **n colonies** | **Mean distance to spatial median** | **PERMDISP F** | ***p*** |
| --- | --- | --- | --- | --- |
| Type 1 | 284 | 0.614 | 5.175 | 0.0243 |
| Type 3 | 90 | 0.564 | — | — |

(D) Collinearity among environmental predictors

| **Pearson correlations (r)** | **Type 1a (21 sites)** | **Type 3a/3b (13 sites)** |
| --- | --- | --- |
| SST – CDOM | 0.095 | 0.261 |
| SST – Depth | −0.365 | −0.423 |
| SST – Surface Chl-a | −0.025 | 0.367 |
| CDOM – Depth | −0.463 | −0.462 |
| CDOM – Surface Chl-a | 0.921 | 0.919 |
| Depth – Surface Chl-a | −0.336 | −0.474 |
| **Variance inflation factors (VIF)** | **Type 1a (21 sites)** | **Type 3a/3b (13 sites)** |
| SST | 1.22 | 1.356 |
| CDOM | 8.249 | 6.909 |
| Depth | 1.516 | 1.454 |
| Surface Chl-a | 7.453 | 7.287 |

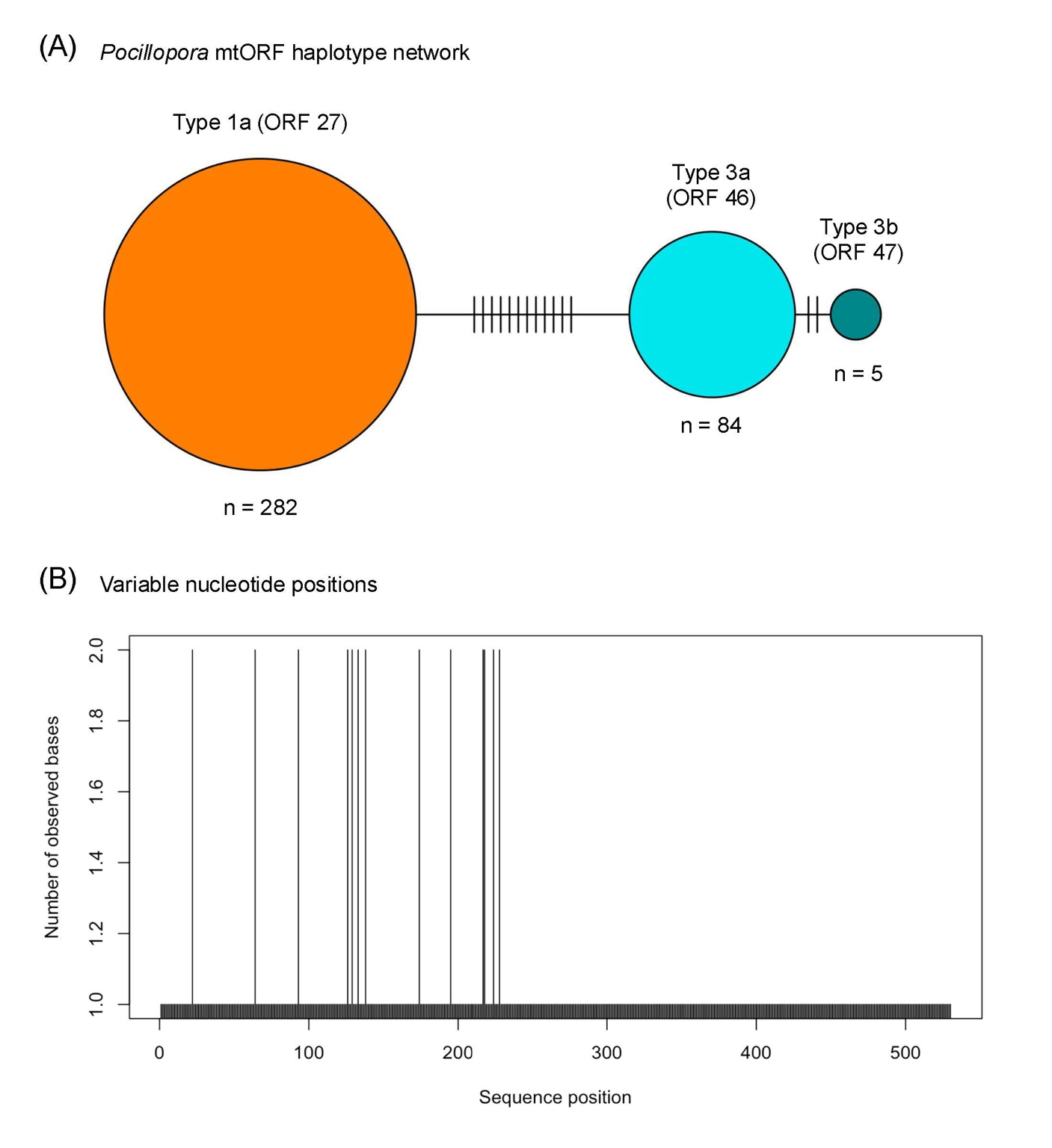

**Figure S2.1. *Pocillopora* mtORF haplotype network and sequence variability**. (A) Median-joining network of mtORF haplotypes. Circle sizes are proportional to sample counts and marks indicate mutational differences. (B) Distribution of variable nucleotide positions across the 529-bp alignment.

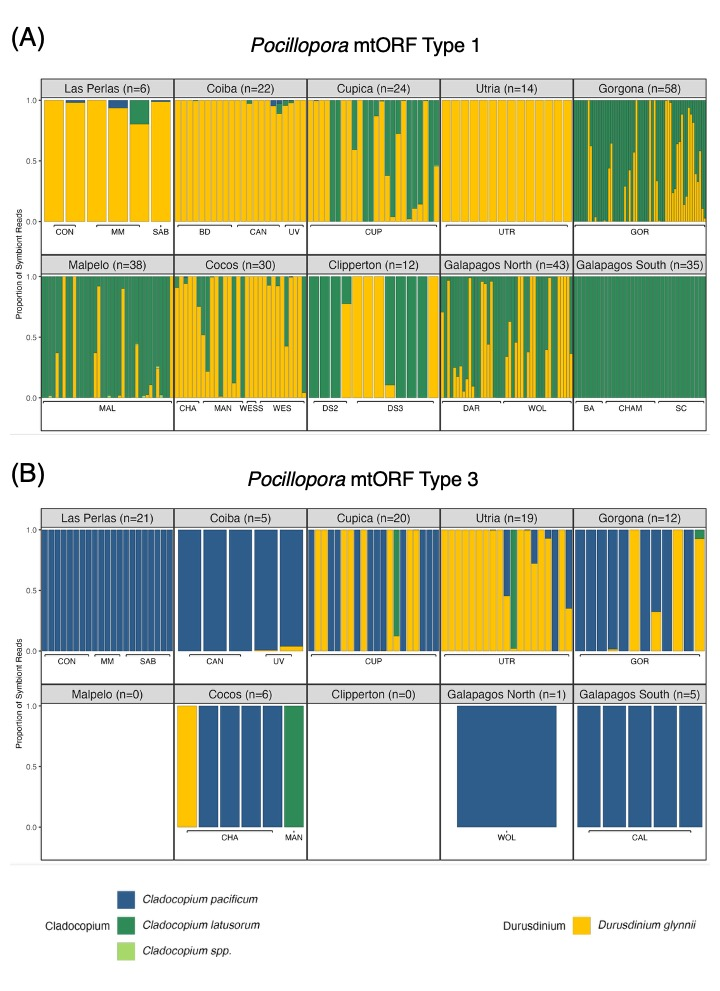

**Figure S2.2.** **Relative abundance of Symbiodiniaceae lineages based on majority ITS2 type profiles**. Bars show the relative abundance of algal symbiont lineages within individual colonies for (A) *Pocillopora* mtORF Type 1 and (B) Type 3. Each bar represents one colony.

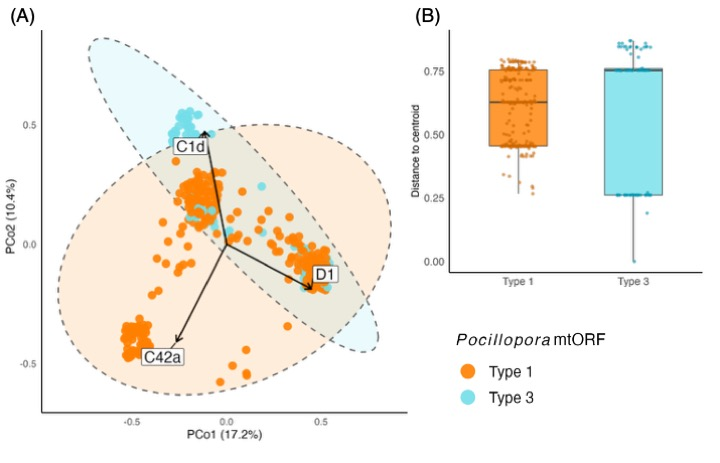

**Figure S2.3.** **Symbiodiniaceae community structure based on majority ITS2 type profiles**. (A) Principal coordinate analysis (PCoA) was computed using Bray-Curtis dissimilarities. Points are coloured by *Pocillopora* mtORF Type 1 and Type 3, and ellipses indicate 95% confidence intervals (CI) around group centroids. Vectors show ITS2 majority profiles most strongly correlated with the observed clustering. (B) Boxplots show multivariate dispersion as the median distance of samples to their group centroid .

**Table S2.4.** **Vector fitting (*envfit*) results for the ITS2 majority type profiles of Symbiodiniaceae community structure in *Pocillopora* corals**.

| *envfit PCoA1 - PCoA2* | | | | |
| --- | --- | --- | --- | --- |
| **ITS2 majority profile** | **R²** | **p** | **Prevalence** | **Mean abundance** |
| D1 | 0.9559 | 0.0001 | 0.4 | 0.297 |
| C42a | 0.9281 | 0.0001 | 0.22 | 0.174 |
| C1d | 0.4402 | 0.0001 | 0.13 | 0.102 |
| D1/D1as | 0.0502 | 0.0001 | 0.07 | 0.058 |
| D1/D1bb | 0.0486 | 0.0002 | 0.05 | 0.033 |
| C42a/C1/C42.2 | 0.0464 | 0.0001 | 0.12 | 0.089 |
| C42.2 | 0.0204 | 0.0189 | 0.06 | 0.048 |

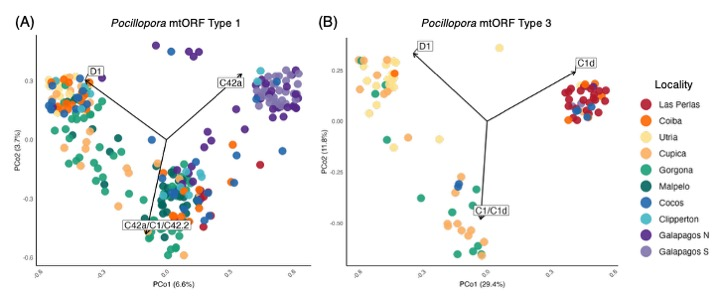

**Figure S2.4. Spatial patterns in Symbiodiniaceae community structure based on majority ITS2 type profiles**. Principal coordinate analyses (PCoA) were computed using Bray-Curtis dissimilarities separately for (A) *Pocillopora* mtORF Type 1 and (B) Type 3. Points are coloured by locality: Vectors indicate majority ITS2 type profiles most strongly correlated with the observed clustering.

**Table S2.5.** **Vector fitting (*envfit*) results for ITS2 majority type profiles of Symbiodiniaceae community structure by locality for the two *Pocillopora* mtORF types.**

| *envfit PCoA1 - PCoA2* | | | | | |
| --- | --- | --- | --- | --- | --- |
| **ITS2 majority profile** | **R²** | ***p*** | **Prevalence** | **Mean abundance** | ***Pocillopora* mtORF type** |
| D1 | 0.98 | 0.0001 | 0.391 | 0.297 | Type 1 |
| C42a | 0.933 | 0.0001 | 0.282 | 0.229 |  |
| C42a/C1/C42.2 | 0.324 | 0.0001 | 0.151 | 0.116 |  |
| D1/D1as | 0.133 | 0.0001 | 0.088 | 0.076 |  |
| C42.2 | 0.06 | 0.0002 | 0.07 | 0.063 |  |
| D1/D1bb | 0.0455 | 0.001 | 0.063 | 0.043 |  |
| C42a/C42.2/C1 | 0.0302 | 0.0133 | 0.078 | 0.065 |  |
| C1d | 0.988 | 0.0001 | 0.433 | 0.413 | Type 3 |
| D1 | 0.979 | 0.0001 | 0.367 | 0.293 |  |
| C1/C1d | 0.465 | 0.0001 | 0.089 | 0.079 |  |
| C1d/C1 | 0.298 | 0.0001 | 0.1 | 0.086 |  |

**Appendix S3. –** Coral physiology

**Table S3.6. Comparison of residual variance structures for physiological linear mixed-effects models (LMMs).**

| **Response** | **Residual variance structure** | **AIC** | **ΔAIC** |
| --- | --- | --- | --- |
| Protein biomass | Homogeneous | 120.843 | 21.498 |
| Protein biomass | varIdent(~1 \| mtORF) | 99.888 | 0.543 |
| Protein biomass | varPower(~fitted) | 99.345 | 0 |
| Protein biomass | varExp(~fitted) | 104.308 | 4.962 |
| Chlorophyll-a | Homogeneous | 255.732 | 23.115 |
| Chlorophyll-a | varIdent(~1 \| mtORF) | 244.491 | 11.874 |
| Chlorophyll-a | varPower(~fitted) | 232.617 | 0 |
| Chlorophyll-a | varExp(~fitted) | 237.13 | 4.512 |
| Symbiont cell density | Homogeneous | 313.641 | 37.098 |
| Symbiont cell density | varIdent(~1 \| mtORF) | 305.283 | 28.739 |
| Symbiont cell density | varPower(~fitted) | 276.544 | 0 |
| Symbiont cell density | varExp(~fitted) | 294.329 | 17.785 |

**Table S3.7. Fixed-effect model selection for physiological linear mixed-effects models (LMMs).** Likelihood-ratio tests (LRTs) under maximum likelihood (ML) comparing nested fixed-effects models. The selected residual variance structure and site random intercept were retained during model comparison.

| **Response** | **Term tested** | **χ²** | **df** | **p** |
| --- | --- | --- | --- | --- |
| Protein biomass | CDOM × mtORF type | 0.283 | 1 | 0.5946 |
| Protein biomass | Depth × mtORF type | 1.187 | 1 | 0.276 |
| Protein biomass | SST × mtORF type | 5.842 | 1 | 0.0156 |
| Protein biomass | CDOM | 0.019 | 1 | 0.8898 |
| Protein biomass | Depth | 0.92 | 1 | 0.3374 |
| Chlorophyll-a | Depth × mtORF type | 0.005 | 1 | 0.9442 |
| Chlorophyll-a | CDOM × mtORF type | 0.27 | 1 | 0.6034 |
| Chlorophyll-a | SST × mtORF type | 10.725 | 1 | 0.0011 |
| Chlorophyll-a | CDOM | 0.235 | 1 | 0.6275 |
| Chlorophyll-a | Depth | 0.174 | 1 | 0.6767 |
| Symbiont cell density | CDOM × mtORF type | 0.003 | 1 | 0.9587 |
| Symbiont cell density | Depth × mtORF type | 3.301 | 1 | 0.0692 |
| Symbiont cell density | SST × mtORF type | 12.973 | 1 | 0.0003 |
| Symbiont cell density | Depth | 2.447 | 1 | 0.1178 |
| Symbiont cell density | CDOM | 2.024 | 1 | 0.1549 |

**Table S3.8. Fixed-effect estimates from final physiological linear mixed-effects models (LMMs).** Fixed-effect estimates, standard errors (SE), t-statistics and *p*-values from the final models refitted using restricted maximum likelihood (REML).

| **Response** | **Term** | **Estimate** | **SE** | **t** | ***p*** |
| --- | --- | --- | --- | --- | --- |
| Protein biomass | (Intercept) | 4.01 | 0.894 | 4.486 | <0.0001 |
| Protein biomass | SST | −0.117 | 0.033 | −3.502 | 0.0044 |
| Protein biomass | mtORF Type 3 | 5.086 | 2.75 | 1.849 | 0.0674 |
| Protein biomass | SST × mtORF Type 3 | −0.181 | 0.097 | −1.869 | 0.0646 |
| Chlorophyll-a concentration | (Intercept) | 9.276 | 1.353 | 6.858 | <0.0001 |
| Chlorophyll-a concentration | SST | −0.291 | 0.051 | −5.691 | 0.0001 |
| Chlorophyll-a concentration | mtORF Type 3 | 17.142 | 5.246 | 3.267 | 0.0015 |
| Chlorophyll-a concentration | SST × mtORF Type 3 | −0.619 | 0.184 | −3.366 | 0.0011 |
| Symbiont cell density | (Intercept) | 11.171 | 2.441 | 4.577 | <0.0001 |
| Symbiont cell density | SST | −0.344 | 0.091 | −3.782 | 0.0026 |
| Symbiont cell density | mtORF Type 3 | 24.938 | 7.74 | 3.222 | 0.0017 |
| Symbiont cell density | SST × mtORF Type 3 | −0.888 | 0.271 | −3.275 | 0.0015 |
